# Oncogenic MYC activity impairs plasmacytoid dendritic cell function across human cancers

**DOI:** 10.64898/2026.12.17.774811

**Authors:** Tobias Wang Bjerg, Isabella Barbutti, Ilenia Papa, Ian Helstrup Nielsen, Christophe Bourges, Rasmus O. Bak, James C. Lee, Martin Roelsgaard Jakobsen

## Abstract

Plasmacytoid dendritic cells (pDCs) play a complex role in the tumor microenvironment (TME), exhibiting both pro- and anti-tumorigenic functions, depending on the context. However, the mechanism underlying this duality remains unclear. Here, using a genome-wide CRISPR screen in multiple cancer cell types co-cultured with pDCs, we identified MYC and its transcriptional targets as key inhibitors of pDC-mediated cytotoxicity. This observation was confirmed by the experimental inhibition of MYC activity in cancer cell lines. Analysis of The Cancer Genome Atlas (TCGA) datasets revealed that high MYC activity correlated with poorer progression-free survival, while pDC infiltration correlated with better outcomes. These findings were further validated by the analysis of single-cell tumor datasets. Finally, we demonstrated that MYC activity in cancer cells was associated with distinct transcriptional states in pDCs, supporting a direct link between tumor-intrinsic MYC activity and pDC function. Collectively, our findings indicate a previously unrecognized tumor-immune interaction, in which tumor-intrinsic MYC activity establishes a broadly immunosuppressive tumor microenvironment that directly restrains pDC antitumoral functions, offering a plausible explanation for the context-dependent roles of tumor-associated pDCs.

## Introduction

Plasmacytoid dendritic cells (pDCs) have primarily been studied for their antiviral functions, particularly in infectious diseases, such as influenza and SARS-CoV-2, owing to their robust production of type I interferons ^1–5^. However, the role of pDCs in cancer development and function within the tumor microenvironment (TME) remains poorly defined ^6,7^. pDCs have diverse functions, including antiviral and proinflammatory cytokine secretion to activate innate immune cells^8,9^, antigen cross-presentation to drive T-cell responses^10–13^, crosstalk with B cells to promote differentiation and class switching^14^, and direct cytotoxicity against virally infected and cancerous cells^15–18^. How these diverse roles of pDCs are interconnected, what drives their distinct phenotypic states, and most importantly, the relative contribution of each role to health and disease remain inadequately understood.

The importance of addressing these questions becomes apparent when examining pDCs in the TME, also known as tumor-associated plasmacytoid dendritic cells (TA-pDCs). The exploration of TA-pDCs across multiple cancer types suggests that their influence on patient outcomes is inconsistent, with no clear consensus on whether they confer beneficial or detrimental effects ^19–28^. In cases where TA-pDCs are associated with poor prognosis, studies have reported downregulation of TLR9, impaired IFN-α production, and increased expression of tumorigenic factors. Conversely, when TA-pDCs correlated with favorable outcomes, they retained TLR9 responsiveness and stimulated effective antitumoral T-cell responses. It is unclear whether these divergent effects reflect the intrinsic functional properties of pDCs or whether pDC behavior is shaped by the prevailing state of the TME. The role of oncogenic transcriptional programs and their effect on immune suppression remains an important issue, to understand how some tumors become “cold” whilst others become “hot” in regards to the TME^29^. We previously developed and validated a hematopoietic stem and progenitor cell culture system that enables us to generate a human *in vitro* pDC model, recapitulating the major phenotypic and functional characteristics of circulating blood pDCs^30–33^. Importantly, this model yielded sufficient numbers of pDCs to enable large-scale functional studies and high-throughput CRISPR screens.

Using this system, we identified the direct cytotoxic antitumor activity of pDCs against human cancer cell lines of diverse histological origins. To define the tumor-intrinsic mechanisms that regulate susceptibility to pDC-mediated killing, we performed genome-wide CRISPR knockout screening in three cancer cell lines. These screens identified a tumor-intrinsic transcriptional program controlled by the transcription factor c-MYC (MYC), a well-established oncogene, as the key determinant of pDC-mediated tumor cell killing. MYC is a known central regulator of tumorigenesis and promotes cancer progression through multiple mechanisms, including increased transcriptional output, cellular proliferation, metabolic reprogramming, and promotion of epithelial–mesenchymal transition and metastatic potential. In addition to these intrinsic effects of cancer cells, accumulating evidence indicates that MYC can shape the tumor microenvironment and promote immune evasion^34–37^.

Our work showed that reduced oncogenic MYC activity enhances pDC-mediated antitumor activity and is associated with improved patient outcomes. This provides a potential link between oncogenic signaling and the functional state of tumor-associated pDCs, which could explain how the oncogenic state of the tumor can influence pDC anti-tumor activity. Thus, rather than representing an intrinsically beneficial or detrimental immune population, the functional impact of tumor-associated pDCs may, at least in part, be dictated by tumor-intrinsic oncogenic programs.

## Materials and Methods

### In vitro generated pDCs

Hematopoietic stem and progenitor cells (HSPCs) were isolated from cord blood and cryopreserved before initiating pDC differentiation. Differentiation was performed as previously described^31,33,38^ and pDCs were cryopreserved after 16-18 days of differentiation. Each pDC sample was thawed 24 h prior to experiments in RPMI-1640 (Cat#: R8758, Sigma-Aldrich) supplemented with 10% fetal calf serum (Cat#: F9665, Sigma Aldrich), 1% L-glutamine (Cat#: 25030024, Thermo Fisher Scientific), 1% penicillin-streptomycin (Cat#: 15140122, Thermo Fisher Scientific) together and recombinant IL-3 (50 ng/mL) (Cat#: 200-03-10UG, Peprotech). Cells were maintained at 1–2e6 cells/mL. pDCs were primed with recombinant IFN-β (250 U/mL) (Cat#: 300-02BC, Peprotech) and IFN-γ (250 U/mL) (Cat#: 300-02-500ug, Peprotech) for 20 h before the initiation of the experiment.

### Cell lines

All lung cancer cell lines and Nalm6 and K-562 cells were obtained from the ATCC. The breast cancer cell lines were kindly donated by Laura Soucek and Joaguin Arribas at Vall d’Hebron University Hospital in 2019, and MV4-II, THP-I, Kasumi-I, REH, and NK-92 were provided by the Laboratory of Rasmus O. Bak at Aarhus University, Department of Biomedicine. All cell lines were maintained in RPMI-1640 supplemented with 10% fetal calf serum (Cat#: F9665, Sigma-Aldrich), 1% L-glutamine (Cat#: 25030024, Thermo Fisher Scientific), and 1% penicillin-streptomycin (Cat#: 15140122, Thermo Fisher Scientific). The cells were tested for mycoplasma contamination before cryopreservation and one week after thawing. The tests were performed using Eurofins Genomics Mycoplasmacheck according to the manufacturer’s protocol.

### Cytotoxicity assays

pDC- and NK cell-mediated killing was measured using several assays, as described below. Cancer cells were either wild type or transduced with a lentiviral vector PGK-eGFP_NL expressing eGFP together with the NanoLuciferase reporter system (Promega). The percentage of GFP cells was >95%.

### Luciferase assay

Cytotoxicity was assessed using an eGFP-NL system. In this system, nanoluciferase is constitutively expressed in eGFP-NL cancer cells but is minimally secreted under normal conditions. However, following cell lysis, nanoluciferase is released and can be quantified in the supernatant. Following co-culture with pDCs, the supernatant was isolated and centrifuged to remove cells, and luciferase in the supernatant was quantified using the NanoGlo Luciferase Assay System (Cat#: N1110, Promega) using as previously described protocol^39^. Luminescence was measured using a Synergy HTX multi-mode plate reader (BioTek) with the Gen5 version 3.04 program. Tumor killing was calculated by normalizing to the luciferase released from the monocultured cancer cells.

### Cancer cell apoptosis

Cytotoxicity was secondly assessed by quantifying apoptosis. Stimulated pDC were co-cultured with wild-type cancer cells at a ratio of 2:1 for 24 h. To measure apoptosis, either pDCs or cancer cells were first stained with Cell Trace Violet (cat#: C34557, Invitrogen) according to the manufacturer’s protocol or using morphology and autofluorescence to distinguish the two cell types by flow cytometry. After 24 h, the cells were harvested and labeled with CellEvent™ Caspase-3/7 Green Flow Cytometry Assay (Cat#: C10427, Invitrogen) according to the manufacturer’s protocol and analyzed immediately using a Cytoflex S 4-Laser system (405, 488, 561, and 638 nm) from Beckman Coulter.

### Live imaging Incucyte

pDCs were co-cultured with cancer cells stably expressing Katushka-Red and further labeled with CellEvent™ Caspase-3/7 Green ReadyProbes™ Reagent (Cat#: R37111, Invitrogen), following the manufacturer’s protocol. Live imaging was performed after 30 min of resting using the Incucyte S3 Live-Cell Analysis System (Sartorius) with 10x objectives, with 3-4 frames per well and with picture intervals of 30-60 minutes over 3 days. The analysis was performed using Sartorius Incucyte proprietary software.

### Blood pDC isolation and RNA sequencing

PBMCs from healthy donors were isolated from fresh leukocyte cones. pDCs were pre-enriched by depleting lineage-positive cells using Miltenyi microbeads (anti-CD3, CD14 and CD56) and LS columns. The negative fraction was then sorted for pDCs, gated on lin- (CD3- CD14- CD56- CD19- CD16-) HLADR+ CD123+ CD304+ cells. Sorted pDCs were cultured in complete medium (RPMI with 10ng/ml IL-3) with either ODN2243 (negative control) or ODN2216 (CpG-A) at 6 ug/ml for 12h. Cells were harvested and lysed with RLT plus buffer, and RNA was extracted using a Qiagen RNAeasy micro kit. 1ng RNA was used to prepare libraries using the Takara SMARTer Stranded Total RNA-Seq Kit v2 (Pico Input Mammalian), and libraries were sequenced on an Illumina HiSeq 2500 platform (PE 100bp reads).

### RNA sequencing

pDCs were stimulated and isolated as previously described^40^. Briefly, pDCs were stimulated with 2.5 ug/mL CpG-A for 12 h before sorting on a FACS Aria III flow cytometer based on CD123 expression. RNA was isolated using the ReliaPrep RNA Cell Miniprep System (Promega, Cat. No: Z6012) according to the manufacturer’s instructions. Following sequencing, CD123 positive sub-populations were pooled for downstream analysis. Differential expression and gene expression analyses were performed using DESeq2 and visualized using ggplot2.

### Flow cytometry

PDCs were stimulated as described in the previous section. After 2 h, Brefeldin A (1/1000) was added, and the cells were incubated for 4 h before harvest. pDCs (100,000-200,000) were harvested and washed before staining for 15 min with a viability marker in PBS at room temperature in the dark. A complete list of antibodies, reagents, and concentrations is provided in table S1. Following viability staining, cells were washed and resuspended in IgG (100 µg/mL) in PBS for 15 min. Surface staining antibodies were added in combination with TrueStain Monocyte blocker and Brilliant Stain buffer in FACS buffer (PBS, 0,5% BSA + 0.09 NaAzide + 1mM EDTA) for 90 min at room temperature. Cells were washed, fixed, and permeabilized using Foxp3 / Transcription Factor Fixation/Permeabilization Kit (Cat#: 00-5521-00, Invitrogen) according to the manufacturer’s protocol. The cells were then incubated for 15 min with intracellular antibodies (or IgG control) with the same supplements as in the previous staining step. The cells were stained overnight at 4⁰C. Before analyzing, the cells were washed twice in permeabilization buffer before resuspension in FACS buffer.

The cells were run on an ID7000 Spectral Cell Analyzer, a full spectrum flow cytometer equipped with five lasers (355, 405, 488, 561, and 637 nm) and 147 fluorescence detectors (SONY Biotechnologies, San Jose, CA), using the ID7000 Acquisition and Analysis Software version 2.0.2 (SONY Biotechnologies, San Jose, CA) utilizing the Weighted Least Squares Method (WLSM) algorithm for spectral unmixing. Following data acquisition and spectral unmixing, data were analyzed using FlowJo10 (BD Biosciences).

### CRISPR/Cas3

Gene knockout in HSPCs was performed as previously described^31,32,41^. Briefly, HSPCs were thawed and expanded in CellGenix® GMP Stem Cell Growth Medium (SCGM) (Cat#: 20802-0500, Sartorius) with the following supplements: penicillin (20 U/ml), streptomycin (20 µg/ml), Flt3-L (100 ng/ml), TPO (50 ng/ml), SCF (100 ng/ml), and UM729 (35 nM) (Catalog #72332, STEMCELL Technologies). Three days later, the expanded stem cells were counted, and 100,000 HSPCs were electroporated with RNPs using the Lonza 4D-Nucleofector™ System (program DZ100). RNPs were prepared by incubating 1.6 ug of each sgRNA together with 3 µg Cas9 protein (Alt-R S.p. Cas9 Nuclease V3, Cat#: 1081058, Integrated DNA Technologies) for 20 min at 25 ⁰C in a total volume of 2 μL. The cells were resuspended in 1M buffer (mannitol (50 mM), KCl (5 mM), Na2HPO4/NaH2PO4 (120 mM) pH 7.2, MgCl2 (15 mM)), combined with the RNP complex, and transferred to a Nucleocuvette strip. Following nucleofection, the cells rested in the strip for 5 min with fresh SCGM before continuing to be cultured at a cell density of 1-5e5 cells/mL. The day after the medium was changed to DC medium, pDCs were differentiated as described previously.

Genetic modifications were validated using the DECODR^42^ online tool (https://decodr.org/) by submitting Sanger-sequenced PCR amplicons encompassing 200-300 bp on either flank of the sgRNA cut site. Sanger sequencing was performed using Mix2Seq (Cat# 3094-0ONMSK, Eurofins Genomics).

### CRISPR screen design

The cancer cell lines were cultured in complete RPMI-1640 (Cat#: R8758, Sigma-Aldrich) supplemented with 10% fetal calf serum (Cat#: F9665, Sigma-Aldrich), 1% L-glutamine (Cat#: 25030024, Thermo Fisher Scientific), and 1% penicillin-streptomycin (Cat#: 15140122, Thermo Fisher Scientific). For spCas9 selection, blasticidin (10 µg/mL) was added and for library selection, puromycin (5 µg/mL) was added to the complete medium. Stable spCas9 cancer cells were transduced with the Garnett MinCas9Library at an multiplicity of infection (MOI) between 0.3-0.5, to achieve a sgRNA coverage between 300-500 cells pr sgRNA. Cells were cultured following transduction with puromycin selection, in a cell number to maintain the sgRNA coverage above 300 cells per sgRNA. On day 7, a total of 5 million cells were isolated for baseline sequencing, and the remaining cells were co-cultured with HSPC-pDCs in a ratio of 2 pDCs to 1 cancer cell. At least 10 million cancer cells were co-cultured with pDC-pr replicates. Three pDC donors were co-cultured with each cancer cell line, as shown in table 1. Cancer cells were co-cultured 2 x 48 hrs with TLR9 stimulated pDCs, and the remaining cells were isolated and cryopreserved prior to DNA isolation.

**Table 1.** Three different cancer cell lines used for the CRISPR screen.

| **Cancer cell** | **Cancer type** | **No. of donors** |
|---|---|---|
| Nalm6 | B-cell lymphoma | 3 pDC donors |
| BT549 | Triple negative breast cancer | 3 pDC donors |
| H2228 | Lung adenocarcinoma | 3 pDC donors |

### Library preparation

DNA was isolated using the Quick-DNA Miniprep kit, according to the manufacturer’s recommendations (Cat#: D3024, Zymo Research). sgRNA sequences were amplified using Q5® High-Fidelity DNA Polymerase (Cat#: M0491, New England Biosystems) according to the manufacturer’s protocols, with a common forward primer SE-U1 and a common reverse primer SE-L1. PCR cycles were between 26-31 cycles based on DNA levels in the samples, as per gel electrophoresis. Samples were pooled following sample tagging with iPCRtag ^43^ and amplified using KAPA HiFi HotStart ReadyMix (Cat#: KK2601, Roche) using the manufacturer’s protocol with five PCR cycles. Following amplification, PCR products were isolated using SPRI beads (Cat#; B23317, Beckman Coulter), and the concentration was determined using a DNA Bioanalyzer. Samples were then pooled, and the libraries were sequenced on an Illumina HiSeq 2500 platform (PE 19bp single end sequencing).

### MaGeck analysis

Following sequencing, the library was unmixed, and each sample was compared to the sgRNA library to obtain the sgRNA count using the MaGeCK test ^44^. The samples were then compared to baseline sequencing using MaGeCK MLE and MaGeCK FLUTE ^45,46^.

### Public Transcriptomic data

The Cancer Genome Atlas data were obtained from the Cancer Genome Database, accessed from the cBio Cancer Genomic Portal, and included clinical data and gene expression data. Data were processed and analyzed according to best practices guidelines ^47^. Cell line expression data were obtained from the Cancer Cell Line Encyclopedia (CCLE; https://sites.broadinstitute.org/ccle).

### Cell composition

Immune fractions and cell composition scores were estimated using the xCell algorithm downloaded from the online database at the University of San Francisco^48,49^

### Gene set enrichment analysis

Gene Set Enrichment Analysis (GSEA) was performed in R using the fgsea package with hallmark gene sets obtained via the msigdbr package. Data visualization and plotting were performed using ggplot2.

### Single cell transcriptomic data

Publicly available single-cell RNA sequencing data were obtained from the CELLxGENE data portal^50–52^. The dataset was imported into R and analyzed using the Seurat package (version 5.5.1). The cells were filtered to retain samples from normal tissues and lung adenocarcinomas. Tumor samples in which no pDCs were detected were excluded from the subsequent analyses. The pDCs were identified based on the cell-type annotations provided with the original dataset.

For the analysis of pDC transcriptional states in lung adenocarcinoma (LUAD), tumor samples were stratified into MYC-high and MYC-low groups using Seurat’s AddModuleScore algorithm based on MYC activity (HALLMARK_MYC_TARGETS_V1) in the malignant cell compartment, as defined by the median expression across malignant cells from all donors. pDCs originating from MYC-high and MYC-low tumor samples were subsequently compared using Seurat’s FindMarkers function to identify differentially expressed genes. Differentially expressed genes were ranked according to their differential expression statistics and used as input for gene set enrichment analysis (GSEA) to identify biological pathways associated with transcriptional differences between pDCs from MYC-high and MYC-low tumors. To compare TA-pDCs with pDCs from normal tissues, Harmony batch correction was integrated to adjust for differences across datasets, and its performance was assessed using principal component analysis.

### Statistical analysis

Statistical differences between sgRNA enrichments were calculated using MaGecK MLE in-built analysis. Differential analysis for both immune cell fractions and gene expression was performed using Limma, with cancer type and immune infiltration as covariates. Survival analyses were performed using Cox proportional hazards regression, with MYC activity and pDC infiltration as covariates. To adjust for heterogeneity in baseline risk across different tumor types, we used stratified Cox models (strata = cancer type). Parameter significance was evaluated using Wald tests, providing hazard ratios (HRs) with 95% confidence intervals (CIs) and associated p-values. Trend analyses between continuous variables (e.g., MYC activity and pDC infiltration) were assessed using linear models, and statistical significance was evaluated using Wald tests for the regression coefficients.

## Results

### Innate activation allows pDCs to function directly as cytotoxic effector cells

To investigate the innate capability of pDCs to elicit antitumoral effects, we established a co-culture system of activated pDCs (activated via the toll-like receptor (TLR)7 or TLR9 pathway) and cancer cells expressing GFP and NanoLuc luciferase or labeled fluorescently. This assay allowed us to track the antitumoral effects of pDCs on multiple cell lines over time using flow cytometry, live imaging, and luciferase assays ^53^ (**Figure 1A**), with an increase in luciferase release directly correlating with cancer cell lysis (**Figure 1B**). Here, we screened 11 different cancer cell lines originating from both hematological and solid tumors. These data showed that some cancer cell lines were less susceptible to pDC killing than others were. REH, Nalm6, MV4-II, H2228, and BT549 showed the highest sensitivity to pDC killing, while K562, H460, and Jimt-1 showed the lowest sensitivity to pDC killing (**Figure 1B**). To further validate these findings, three cancer cell lines were analyzed using the Incucyte live imaging system over 3 days with activated caspase 3/7 as a readout for cytotoxicity (**Figure 1C, Figure S1**). In this study, we observed distinct kinetic patterns for pDC-mediated cytotoxicity. There was a faster initiation of apoptosis in suspension cancer cells (Nalm6), which was followed by a plateau, compared to the adherent cell lines (BT549 and H2228) that displayed slower initial killing but increased substantially towards day 3. Interestingly, using high-resolution live fluorescence imaging, we observed that only pDCs in close proximity to cancer cells were able to mediate rapid cell death (**Figure 1D**). Thus, we next investigated whether direct cell-cell contact was required for pDC-mediated tumor cell killing. To address this, pDCs and cancer cells were cultured either in direct contact or physically separated using a Transwell system that only permitted the exchange of soluble factors. Cytotoxicity was observed only under direct co-culture conditions, indicating that pDC-mediated tumor cell killing requires direct contact with cancer cells (**Figure 1E**). Activation of pDCs with CpG-A results in the release of type I IFNs, which can affect cancer cell viability^54^; however, blocking IFNAR signaling in co-culture assays did not affect the ability of pDCs to kill target cells (**Figure 1F**).

**Figure 1.**
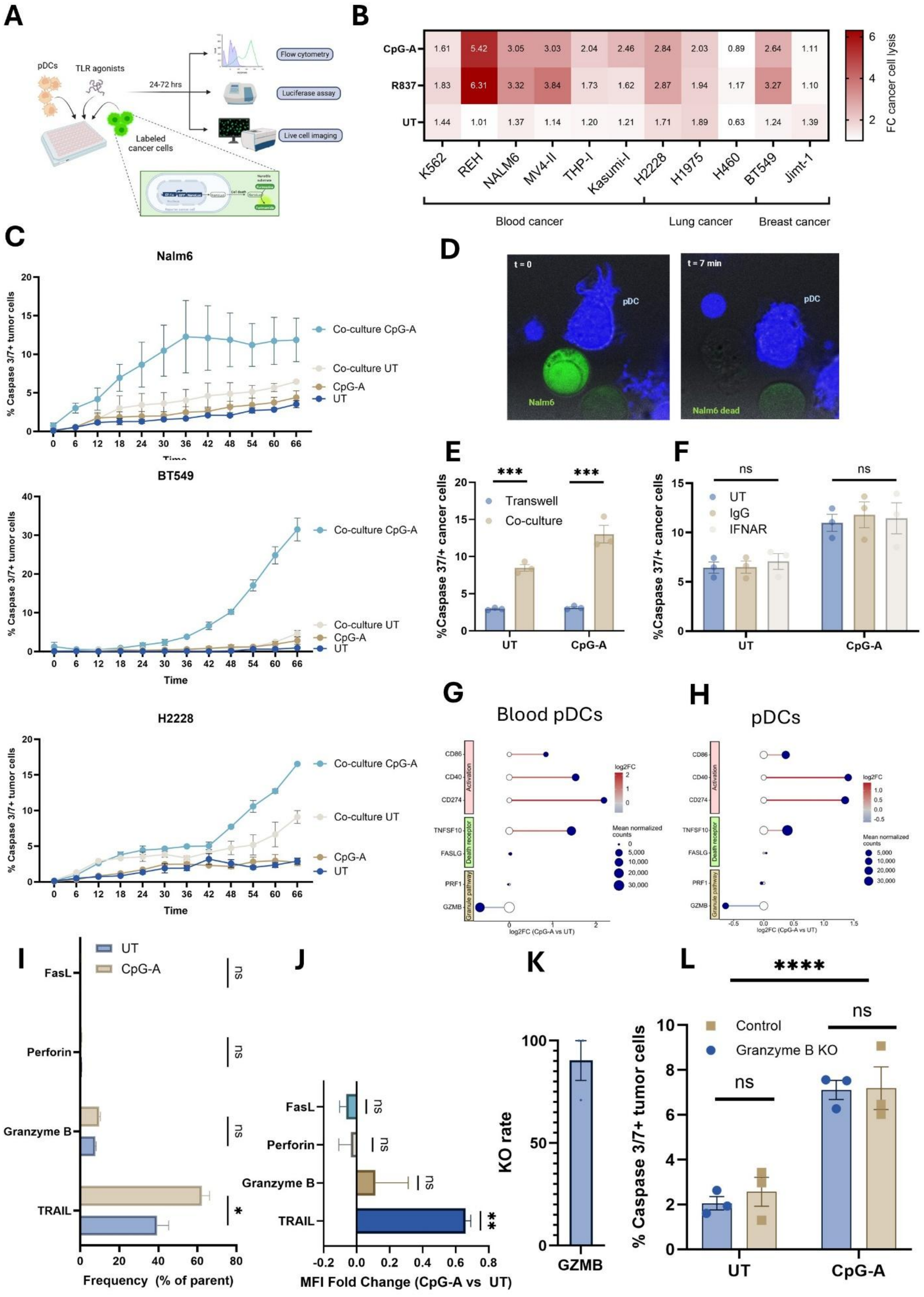
Human pDCs exhibit a functional and transcriptomic cytotoxic profile. **A)** Workflow showing how plasmacytoid dendritic cells were co-cultured with genetically modified fluorescently tagged cancer cells. This was used to estimate cancer cell lysis via flow cytometry or live imaging. Utilizing the luciferase production it was possible to estimate cancer cells sensitivity to pDC cytotoxicity by measuring cancer cell specific luciferase release. **B)** Luciferase expressing cancer cells were co-cultured with untreated pDCs or R837 (2.5 ug/mL) or CpG-A (2.5 ug/mL) stimulated pDCs for 48 hrs (n=2) and sensitivity to pDC cytotoxicity was estimated by subtracting the luciferase release from control cells. The colour bar indicate fold change increase in cell lysis specific luciferase release compared to cancer cells cultured alone. **C)** Nalm6, BT549 and H2228 cancer cells were co-cultured with unstimulated or CpG-A (2.5 ug/mL) stimulated pDCs and stained with Caspase 3/7 dye to analyze cancer apoptosis over 3 days using the Incucyte Live imaging system. Percent Caspase 3/7+ cells was quantified as a measure of apoptosis. Data represent mean values of 2 independent pDC donors done in 4 biological replicates. **D)** Representative microscopic images showing direct contact between pDCs and Nalm6 cells prior and just after cancer cell lysis **E)** Nalm6 cells and CpG-A (2,5 ug/mL) stimulated pDCs were physically separated using a 0.2 µm transwell system, preventing cellular migration between chambers. After 24 hours, apoptosis was measured by flow cytometry using Caspase 3/7 dye. Data represent 3 biological replicates ± SEM; statistical significance was determined using a one-tailed Student’s t-test. **F)** CpG-A (2,5 ug/mL) stimulated pDCs were co-cultured with Nalm6 cells in the presence of IFNAR1 monoclonal antibody or isotype control for 24 hours before apoptosis analysis. Data represent mean ± SEM of 3 independent donors; statistical significance was assessed using two-way ANOVA. **G-H)** Bulk RNA sequencing of hematopoietic stem and progenitor cell–derived plasmacytoid dendritic cells (HSPC-pDCs) and blood-derived pDCs (blood-pDCs) stimulated with 2.5 ug/mL or 6 ug/mL CpG-A respectively for 12 hours. Using differentially expressed gene (DEG) analysis differences in expression of common activation and cytotoxic markers were analyzed. **I-J)** Flow cytometry analysis of selected markers on HSPC-pDCs for cytotoxicity following CpG-A (2.5 ug/mL) stimulation for 6 hrs displaying **(I)** percentage positive cells and **(J)** fold change in median fluorescent intensity**. K)** GZMB knockout was performed in HSPCs prior to differentiation into pDCs. Knockout efficiency was validated post-differentiation using DNA sequencing (∼95% efficiency). **L)** Nalm6 cells co-cultured with GZMB KO pDCs or WT pDCs. Cytotoxicity was measured using Caspase 3/7 activity via the Incucyte live imaging system, and values are shown at 24 hours post co-culture.

To investigate whether pDCs exhibited a transcriptional profile that explains their killing capacity, we performed bulk RNA-seq on *in vitro*-generated pDCs as well as pDCs isolated from blood, following innate stimulation with CpG-A. Comparison of unstimulated pDCs with CpG-A-stimulated pDCs showed a clear increase in the expression of several proinflammatory and cytotoxic molecules, such as PD-L1, CD86, and TRAIL, whereas Granzyme B was shown to be downregulated upon stimulation (**Figure 1G, H, Figure S2**). We validated these results by functional protein expression, confirming that TRAIL was increased upon CpG-A stimulation, whereas no difference was observed in Granzyme B expression (**Figure 1I, J**). Next, we generated pDCs with a genetic knockout (KO) of Granzyme B to verify whether it was essential for pDC cytotoxicity (**Figure 1K**). However, granzyme B KO did not affect the ability of pDCs to kill cancer cells (**Figure 1L**). Altogether, these results indicate that pDCs elicit direct antitumor cytotoxicity through a cell contact-dependent mechanism that is independent of Granzyme B, a canonical cytotoxic mediator, suggesting a distinct killing mechanism.

### MYC network of proteins confer resistance to pDC-mediated killing

To examine the antitumoral role of pDCs in an unbiased manner, we established a genome-wide CRISPR KO screen in multiple cancer cell lines to identify mechanisms that drive resistance to pDC-mediated killing. Based on our initial screening, we selected three cancer cell lines with distinct sensitivities and kinetics for pDC-mediated cytotoxicity. These included Nalm6 (a suspension B-cell lymphoma line) and two adherent cancer cell lines, BT549 (originating from triple-negative breast cancer) and H2228 (a lung adenocarcinoma cell line) (**Table 1**). Each cancer cell line was lentivirally transduced to stably express spCas9^55^ and subsequently transduced with the Garnett Lab MinLibCas9 guide RNA (gRNA) lentiviral library^56^ (**Figure 2A**). The expression of spCas9 and its gene editing functionality was validated via flow cytometry (**Figure S3**). Cells were cultured under puromycin selection for a week to allow for the dropout of essential genes. Immediately prior to the pDC co-culture, genomic DNA (gDNA) was harvested as a baseline sample from each cell line. Each modified cancer cell line was co-cultured with CpG-A-stimulated pDCs for 48 h. Surviving cancer cells were isolated and subsequently rechallenged in another round of co-culture with freshly stimulated pDCs for 96 h. gDNA was extracted from the residual surviving cancer cells, and the CRISPR library was amplified, barcoded, pooled, and subjected to next-generation sequencing to quantify sgRNA abundance. The sequenced data was mapped to the MinLibCas9 library (**Figure S4**) and sgRNA sequencing counts for each sample and donor were analyzed using MAGeCK-MLE (Model-based Analysis of Genome-wide CRISPR-Cas9 Knockout - Maximum Likelihood Estimation), which calculates a β-value representing the maximum likelihood that a specific sgRNA is responsible for dropout in the screen^44–46^.

**Figure 2.**
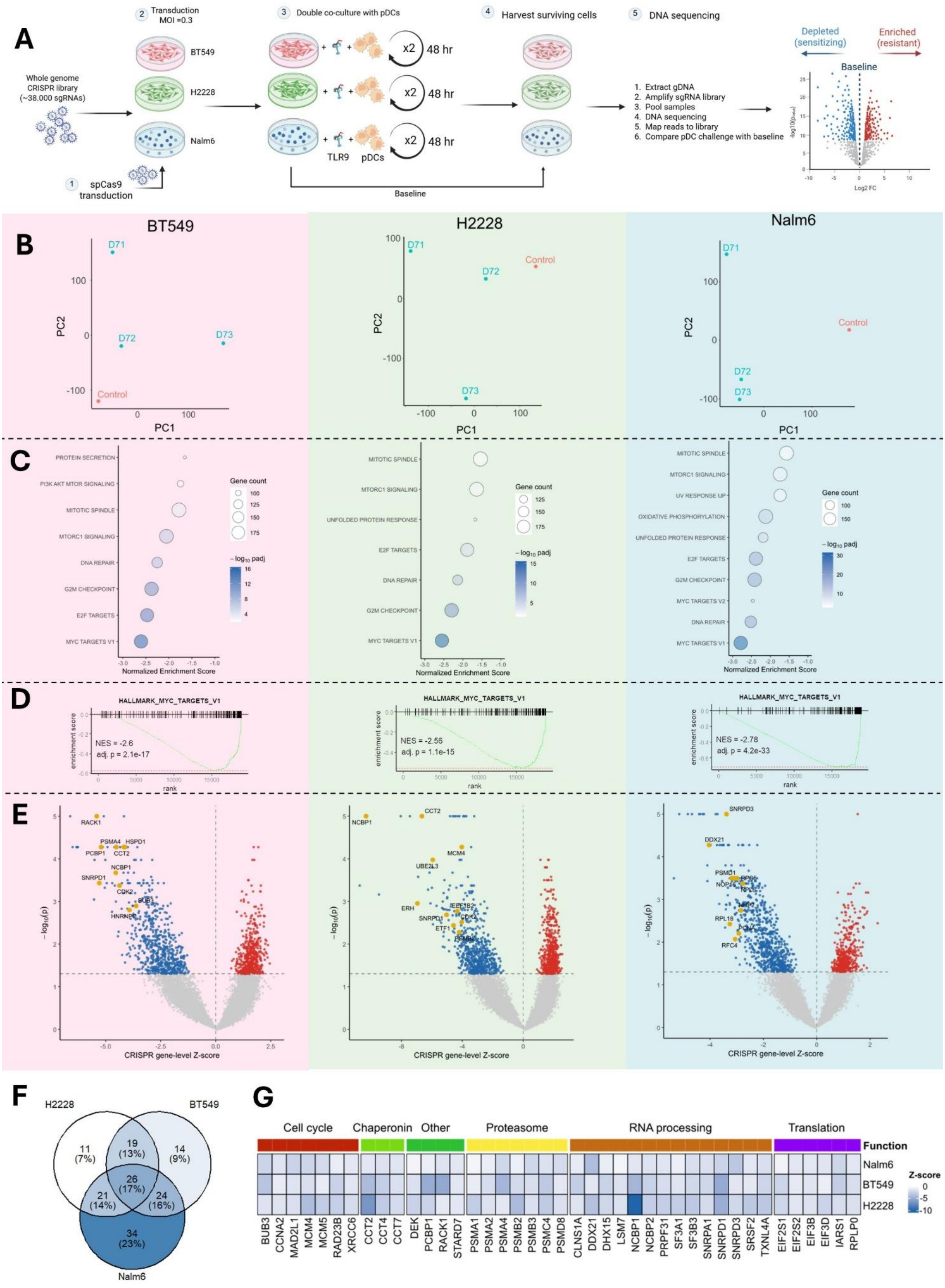
Genome wide CRISPR screen identifies oncogenic C-MYC activity as an inhibitor of pDC antitumoral function. **(A)** Experimental design of the genome-wide CRISPR knockout screen. Cancer cells were expanded to 50–100 million cells before transduction with a lentiviral CRISPR library at a multiplicity of infection (MOI) of 0.3–0.5, achieving an average coverage of 300–500 cells per sgRNA. Each screen was performed with pDCs from three independent donors. A baseline sample was taken one week after library selection and prior to pDC challenge. Cancer cells were co-cultured with CpG-A (2.5 ug/mL) stimulated pDCs for 2×48 hrs before the genomic DNA from surviving cancer cells were harvested. DNA library was prepared for multiplex sequencing and the raw counts was mapped and analyzed using the MaGeCK MLE pipeline **(B)** Following mapping to the sgRNA library, principal component analysis was performed for each cancer cell line as quality control. **(C)** Using a CRISPR based Z-score from the MaGeCK MLE pipeline, Gene set enrichment analysis was performed for each cell line using, using Hallmark gene sets from the Molecular Signatures Database (MSigDB) to identify enriched pathways **(D)** Enrichment plots for MYCtarget_V1 for all three cancer cell lines. **(E)** Volcano plots showing depleted and enriched genes for each cell line. The top 10 genes from the GSEA analysis are highlighted for each cell line. **(F)** Venn diagram showing the overlap of leading-edge genes from the GSEA of the Hallmark MYC_Targets_V1 gene set across the three cell lines. **(G)** Heatmap of the overlapping depleted genes between all three cell lines with manually labeled biological process.

To evaluate the performance and validity of the CRISPR screen, we conducted principal component analysis (PCA) (**Figure 2B**). Although the analysis revealed notable pDC donor-to-donor variance, a distinct clustering pattern separated the controls from the experimental samples, confirming the overall quality and robustness of the screen. Given the distinct genetic and phenotypic profiles of the three cancer cell lines, we did not anticipate the identification of a single gene that would confer resistance across all models. Instead, we focused on identifying commonly enriched pathways. To this end, we performed Gene Set Enrichment Analysis (GSEA) using the hallmark gene sets and the differential CRISPR screen score (**Figure 2C**).

Several pathways related to cell maintenance and homeostasis, including *G2M checkpoint* and *DNA repair*, were significantly enriched in different cancer cell lines. Notably, the most consistently enriched pathway across all three cell lines was *MYC_targets_*V1 (**Figure 2D**), which comprised genes transcriptionally regulated by the oncogene *c-MYC* ^57^.

As *c-MYC* is frequently amplified and dysregulated across diverse cancer types, we investigated this pathway in more detail^34^. Analysis of the leading-edge genes driving gene set enrichment on the volcano plot showed that MYC transcription-controlled genes were depleted in all three cancer cell lines (**Figure 2E**). Exploring MYC-regulated genes revealed that approximately half of the enriched genes in each cell line overlapped with one or both of the other cell lines (**Figure 2F**). These genes were involved in multiple cellular mechanisms (**Figure 2G**). Altogether, these data indicate that a MYC transcriptional program could alter tumor phenotypes in a way that may compromise the anti-tumoral effect of pDCs.

### MYC activity correlates functionally with cytotoxic function of pDCs

To determine whether tumor-intrinsic MYC activity was associated with susceptibility to pDC-mediated cytotoxicity, we integrated publicly available transcriptomic data from cancer cell lines used in the initial cytotoxicity screen with their experimentally measured susceptibility to pDC killing (see **Figure 1B**). Gene Set Variation Analysis was used to estimate the gene set enrichment variation for MYC_targets_V1 across individual samples in the data obtained from the CCLE. By integrating these datasets, we performed a Pearson correlation analysis. This revealed a statistically significant negative correlation between oncogenic MYC transcriptional programs and sensitivity to pDC-mediated killing, indicating that cancer cell lines with higher baseline MYC activity were less susceptible to killing by unstimulated pDCs (**Figure 3A**). To functionally validate these findings, we treated Nalm6, BT549, and H2228 cells with the MYC inhibitor MYCi975 prior to co-culture with pDCs. MYC inhibition significantly increased pDC-mediated cytotoxicity in all three cancer cell lines (**Figure 3B**). Notably, this increase was also observed in the absence of exogenous innate stimulation, whereas MYC inhibition had a limited effect when the pDCs were pre-stimulated. In contrast, oncogenic MYC inhibition did not alter the susceptibility to the cytotoxic activity of the NK cell line, NK-92. This suggests that this effect is not a general consequence of increased susceptibility of cancer cells to immune-mediated killing (**Figure 3C**). Collectively, these results indicate that MYC-regulated genes and MYC activity in cancer cells play a critical role in suppressing pDC-mediated tumor cell death, which may not affect other immune cells.

**Figure 3.**
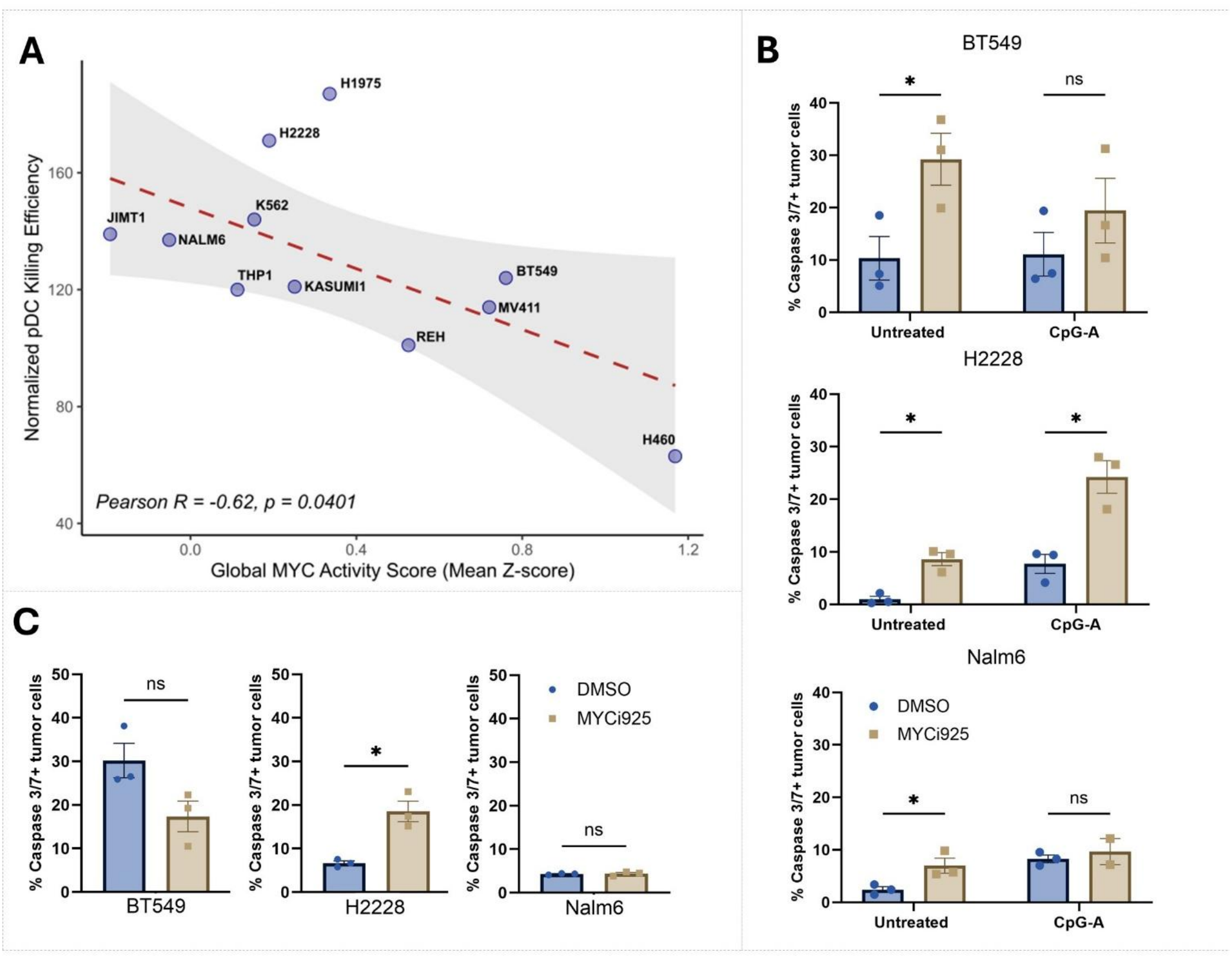
Functional MYC inhibition improves pDC antitumor function. **(A)** Gene Set variation analysis on MYC_targets_V1 on public available RNAseq data was used to estimate baseline MYC activity in cancer cell lines. MYC activity was compared to pDC cytotoxicity against these same cells. Correlation between killing and MYC activity was estimated using Pearson Regression analysis. **B)** Cancer cells were incubated with 6 uM MYCi975 or DMSO for 2 hrs before co-culture with pDCs. Killing was estimated after 24 hrs using Caspase 3/7 on flow cytometry. **C)** Cancer cells were incubated with 6 uM MYCi975 or DMSO for 2 hrs before co-culture with NK-92 cells. Killing was estimated after 24 hrs using Caspase 3/7 on flow cytometry. Data represents 3 independent pDC donors with two technical replicates. Values are shown as mean ± SEM, and statistical significance was determined using a one-tailed Student’s t-test (p < 0.05).

### MYC activity and pDC infiltration are associated with opposing outcomes in cancer patients

Next, we sought to understand whether the effect of tumor-based MYC activity on pDC function extends from *in vitro* findings to clinical relevance. To understand the role of MYC and pDC transcriptomic profiles on cancer progression, we accessed RNA sequencing data from The Cancer Genome Atlas (TCGA) database. We obtained clinical metadata and determined RNAseq-based immune composition scores using xCell^48^. The published literature has shown that MYC expression is a poor surrogate for its activity^58^. Instead, as a proxy for MYC activity, we used Gene Set Variation Analysis of the Hallmark gene set *MYC_targets_V1* which includes 200 genes under the transcriptional control of MYC^59,60^. We then performed Cox regression analysis for progression-free survival across cancer types, incorporating total immune cell infiltration and pDC infiltration as covariates (**Table S2**). Using both random-effects and common-effects models, we observed that increased MYC activity was associated with worse patient outcomes (lower risk of progression-free survival) across the TCGA dataset (**Figure 4A**, **Table S3**). Using the same model to address the effect of pDCs, we found that pDCs correlated with increased progression-free survival overall (**Figure 4B, Table S4**), with a better correlation with survival in Adrenocortical Carcinoma (ACC), Breast Invasive Carcinoma (BRCA), Cervical Squamous Cell Carcinoma and Endocervical Adenocarcinoma (CESC), Head and Neck Squamous Cell Carcinoma (HNSC), Prostate Adenocarcinoma (PRAD), and Rectum Adenocarcinoma (READ).

**Figure 4.**
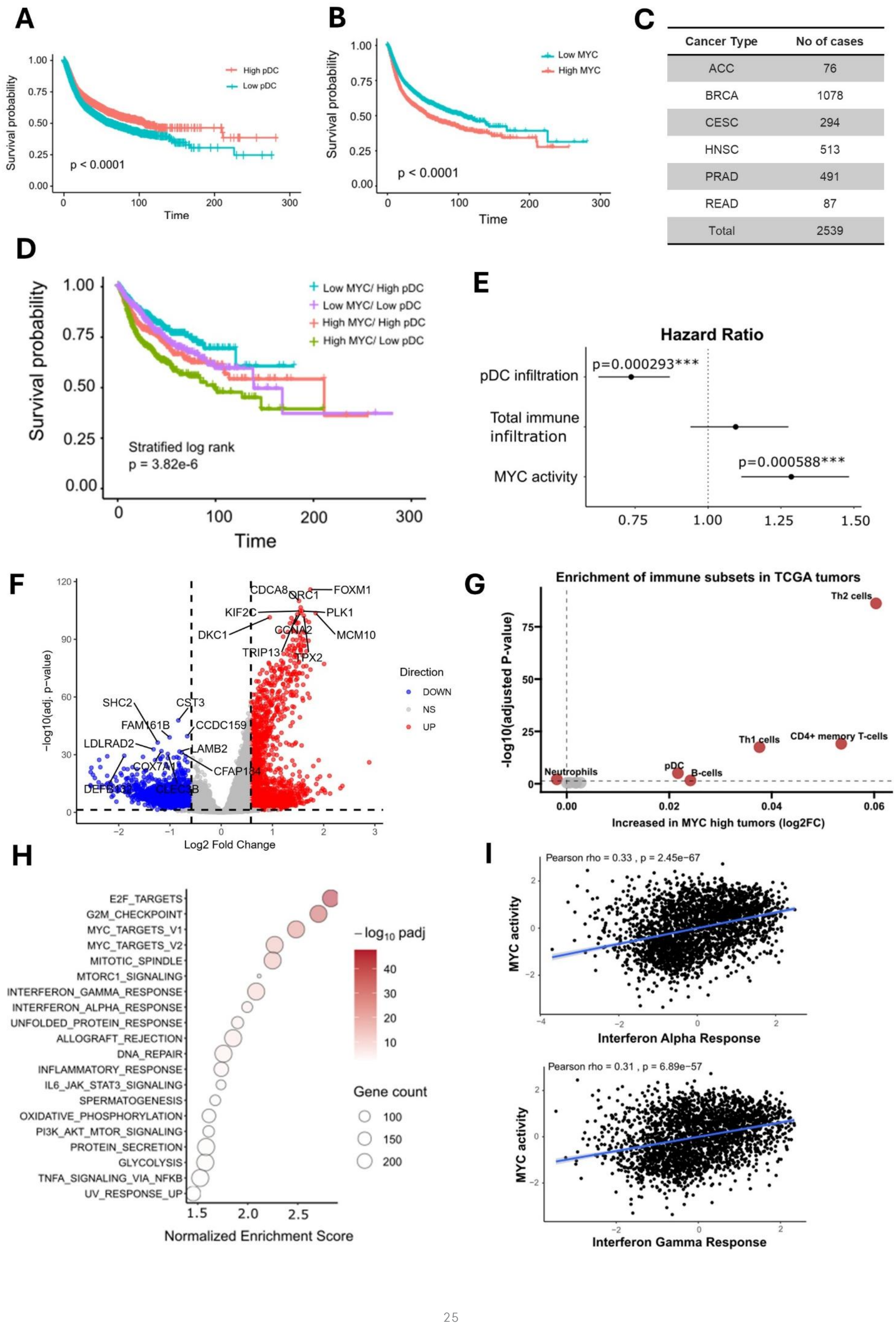
MYC activity correlates with decreased protective effect of pDCs across multiple cancers. Clinical data, transcriptomic data, and xCell immune cell composition were analyzed using TCGA data. Correlation between **A)** MYC activity and **B)** pDC score and progression-free survival shown as a Kaplan-Meier curve with trend analyses between continuous variables (i.e. MYC activity and pDC infiltration) were assessed using linear models. **C)** Tumor datasets with the largest correlation between pDC scores and better survival were named the pDC cohort. The pDC cohort was grouped into tumors with high and low pDC infiltration (median) and high and low MYC activity (median), as described previously. **D)** Kaplan Meier curves showing how each of these groups correlates with progression-free survival. **E)** Hazard ratio of the pDC cohort for pDC infiltration, immune infiltration, and MYC activity. The pDC cohort was further filtered to include only those tumors with high pDC scores (>median). Using transcriptomic data, differential gene expression analysis using Limma was performed on the pDChigh cohort, adjusting for total immune infiltration and the origin of cancer tissue. **(F)** Volcano plot displaying significantly upregulated and downregulated genes in MYC-low tumors. Statistical significance was set at an adjusted p-value <0.05, and a >1.5 fold change. **(G)** Using xCell scores for all major immune subtypes, differential expression analysis using Limma was performed on the pDC cohort, adjusting for total immune infiltration and the origin of cancer tissue. Cell subsets significantly decreased or increased in tumors with low MYC activity (red). Gray dots = not significant. **(H)** Gene Set enrichment analysis shows the significantly enriched hallmark pathways in MYC low tumors. **I)** Pearson correlation between MYC activity in tumors and hallmark pathways IFNα and IFNγ response. Statistical significance was determined using an adjusted p-value of <0.05, as calculated by fgsea

To better understand the role of TA-pDCs, we pooled previously identified cancer types in which pDC infiltration showed the strongest association with improved survival (**Figure 4C**). This combined group was termed as the pDC cohort. To account for baseline differences in clinical risk across cancer types, we performed Cox regression analysis for progression-free survival, adjusting for age, disease stage (early stage I; late stage II–III), and cancer tissue of origin. This approach allowed us to estimate within-cancer risk while controlling for confounding clinical variables. To assess the relationship between pDC infiltration, clinical outcome, and MYC activity, we stratified the pDC cohort into four groups based on median MYC activity and median pDC infiltration levels (**Figure 4D-E**). Consistent with our experimental observations, high MYC activity attenuated the protective effects of pDC infiltration. Importantly, patients with low pDC infiltration and high MYC activity (pDC_low_/MYC^high^) exhibited the poorest prognosis, whereas those with high pDC infiltration and low MYC activity (pDC^high^/MYC_low_) displayed the most favorable outcomes (**Figure 4D**). This trend remained significant after adjusting for the cancer tissue of origin. Interestingly, in this cohort, pDC infiltration was also associated with improved progression-free survival, whereas total immune cell infiltration was not (**Figure 4E**). To explore whether MYC activity might alter pDC function, we analyzed the correlation between MYC activity and immune cell infiltration and the transcriptomic profile across all six tumors in the pDC cohort. We focused on tumors with high pDC infiltration (>median) and stratified them into two groups based on MYC activity (MYC^high^ and MYC_low_). Using the differential gene expression tool limma ^61^ we compared gene expression profiles (Figure 4F) and xCell immune scores (**Figure 4G**) to identify differences that characterize MYC^high^ and MYC_low_ tumors. Tumors with high MYC activity exhibited increased infiltration of B cells, Th1 cells, CD4+ effector memory T cells, and most notably, Th2 cells. In contrast, MYC_low_ tumors showed higher neutrophil levels (**Figure 4G**). Hallmark gene set enrichment analysis revealed that MYC_low_ tumors were characterized by downregulation of several inflammatory pathways (**Figure 4H**). Notably, the pathways “TNFα signaling via NF-κB”, “IL6/JAK/STAT signaling”, “Inflammatory Response,” and “Interferon α/γ response” were all enriched, suggesting a dysregulated inflammatory profile. Direct comparison revealed a robust positive correlation between MYC activity and pDC-specific transcriptional signatures, specifically the interferon α and interferon γ responses (**Figure 4I**). Altogether, these data suggest that MYC activity not only promotes a broadly dysfunctional immune microenvironment, but may also directly affect the functionality of pDCs, which worsens patient outcomes.

### Oncogenic MYC activity shapes the transcriptional state of intratumoral pDCs

Although RNA-seq and clinical data from TCGA provide insights into broad patterns across patients and tumor types, this approach lacks the resolution to explore how single cells and immune cell subsets correspond to oncogenic MYC activity. To overcome this, we employed a single-cell strategy to investigate pDC transcriptional changes in lung adenocarcinomas (LUAD) with high MYC activity compared to tumors with low MYC activity and healthy lung tissue. Using the CellXGene database^50^ we obtained scRNA-seq data from normal tissue^51^ and LUAD tissue^52^ which included published cell annotations of both malignant cells and pDCs. The dataset was filtered to include only normal tissues and LUAD samples, and samples lacking detectable pDCs were excluded from the analysis (**Figure 5A**). Tumor samples were stratified according to MYC activity in the malignant cell compartment, and pDCs from MYC-high and MYC-low tumors were compared (**Figure 5B**). Differential gene expression analysis was performed using Seurat by comparing pDCs from MYC-high and MYC-low tumor samples. The resulting differentially expressed genes were ranked according to their differential expression statistics and used for gene set enrichment analysis to identify biological pathways associated with pDC transcriptional states. First, UMAP analysis was performed on the pDCs and stratified based on MYC activity in the tumor (**Figure 5C**). Here, we observed a clear distinction between pDCs from MYC-low tumors and pDCs from MYC-high tumors. Gene Set Enrichment Analysis on the Hallmark database on the differentially expressed genes in the pDCs between the two groups showed that only two pathways were enriched in MYC-high tumors: interferon α response and interferon γ response (**Figure 5D**). This was similar to observations from TCGA dataset. To confirm that this difference in the pDC phenotype was derived from the tumor microenvironment, we sampled a dataset in which pDCs had been annotated from healthy lung tissue in scRNA-seq. We first performed a harmony-based batch correction (**Figure S5**) before comparing MYC_low_, MYC^high^, and Healthy pDCs in UMAP (**Figure 5E**). This clearly demonstrated that pDCs from normal tissue clustered much closer to pDC from MYC low tumors than to MYC high tumors. This was further confirmed by analyzing the top 100 DEGs in pDCs in MYC low (**Figure 5F**) and MYC high (**Figure 5G**) and comparing the expression of these genes with pDCs from MYC high tumors and normal tissue. Genes that were highly expressed in pDCs in MYC-low tumors were also highly expressed in pDCs from normal tissue, and similarly for weakly expressed genes. To identify potential genes that might directly affect pDC function, we manually examined DEGs. Here, we observed several genes that were upregulated in MYC^high^ pDCs, including *HMGB2* and *SHD*, as well as genes that were upregulated in MYC_low_ pDCs, including *FOS* and *SOX4* (**Figure 5H**). These genes are either involved in pDC lineage commitment or have immunomodulatory roles that could explain the differences in the pDC phenotype^62–65^.

**Figure 5.**
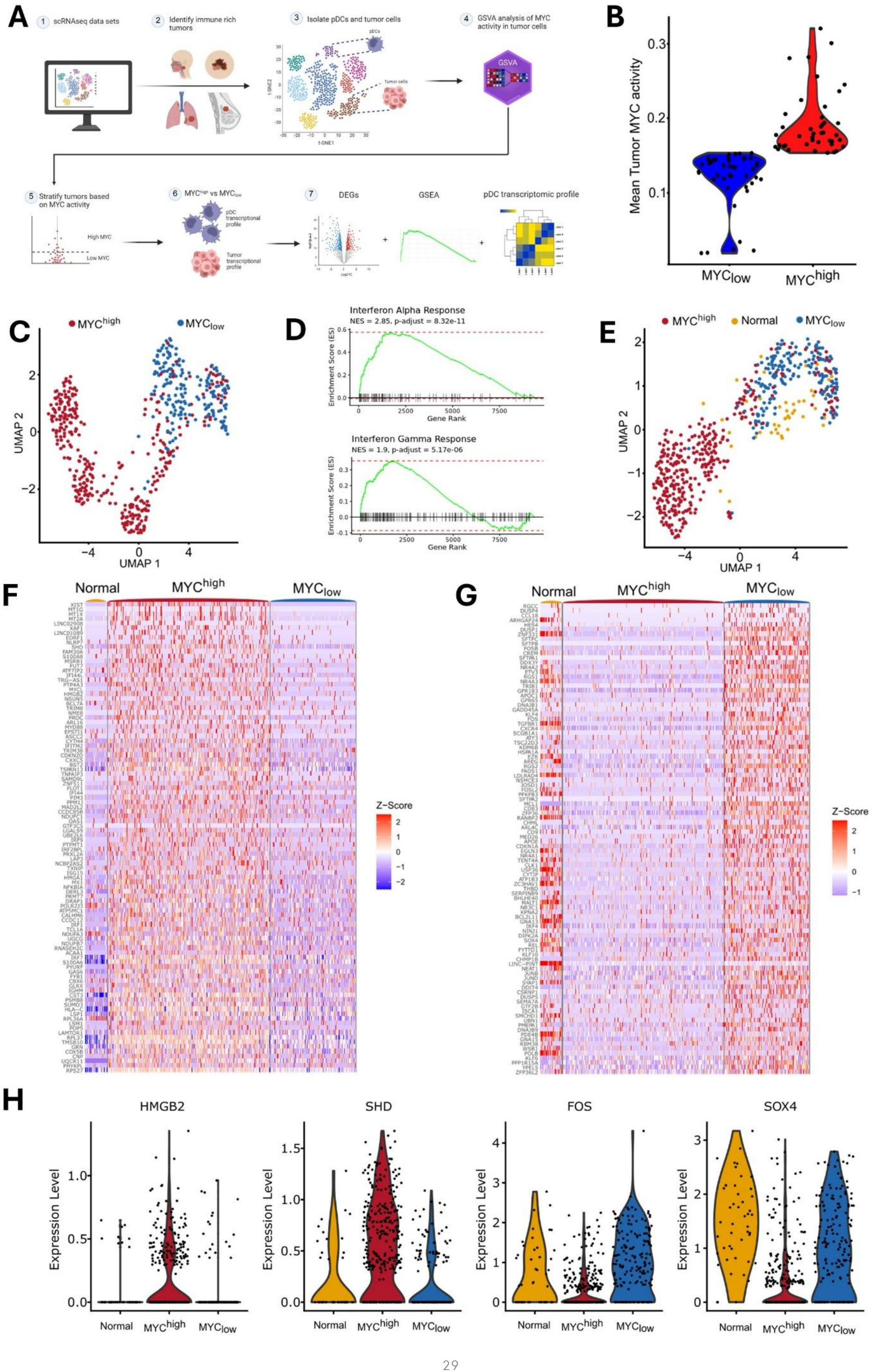
MYC activity correlates with decreased protective effect of pDCs across multiple cancers. **A)** Schematic overview of the workflow used for scRNA-seq analysis of tumor and normal lung tissues. pDCs and malignant cells were identified based on established author annotations and extracted for downstream analyses. **B)** MYC activity scores were calculated for tumor samples and used to stratify lung adenocarcinoma tumors into the MYC^high^ and MYC^low^ groups. **C)** UMAP visualization of pDCs from lung adenocarcinoma tumors, colored according to MYC activity group. **D)** Gene set enrichment analysis of pDCs from MYC^high^ tumors showing hallmark pathways enriched in MYC^high^ compared to MYC^low^ tumors. **E)** UMAP visualization of pDCs from lung adenocarcinoma tumors and normal lung tissues. Genes differentially expressed between pDCs from MYC^high^ and MYC^low^ tumors were identified using the Seurat FindMarkers algorithm. Heatmap showing normalized expression of the top 100 differentially expressed genes enriched in **F)** MYC^high^ tumors and **G)** MYC^low^ tumors in pDCs from both MYC groups and compared with pDCs from normal lung tissue. **H)** Expression of genes associated with pDC function in pDCs from MYC^high^ tumors, MYC^low^ tumors, and normal lung tissues.

In conclusion, these analyses indicate that pDCs are specifically reprogrammed by MYC activity in the TME, which gives them an abnormal type I interferon profile that does not correlate with better pDC function, tumor control, or patient survival.

## Discussion

In this study, we used a whole genome CRISPR-KO screening approach to discover that tumor-intrinsic MYC activity across tumors of different origins impaired the cytotoxic functions of human pDCs. We confirmed this by pharmacological MYC inhibition experiments and extended our observations to publicly available TCGA data and single-cell resolved transcriptomic activity of pDCs in tumors. Our work demonstrates a positive association between pDC infiltration and progression-free survival, which appears to be diminished in tumors with high MYC activity. We propose that this effect is driven by a MYC-induced pro-tumorigenic process that promotes immunosuppression and inhibits pDC antitumor functions. Tumor-intrinsic MYC activity therefore emerges as a determinant of whether pDC infiltration confers clinical benefit, offering a framework for the divergent roles ascribed to TA-pDCs.

MYC activity has long been associated with poor clinical outcomes and has been extensively studied in relation to patient prognosis, transcriptional programs, and its role in shaping the TME ^34,58^. However, our understanding of pDCs within the TME remains limited, with no satisfactory evidence explaining the contradictory roles of pDCs in cancer. One study showed that intrinsic MYC activity in pDCs dampens IRF7 driven interferon responses^66^, but to our knowledge, no study has investigated the role of tumor-intrinsic MYC activity in relation to pDCs. The mechanism by which tumor-intrinsic MYC restrains pDC cytotoxicity is not yet defined, but our data add new evidence of relevance. First, pDC-mediated killing required direct cell–cell contact, proceeded independently of IFNAR signaling, and was unaffected by knockout of granzyme B, indicating a contact-dependent modality distinct from the canonical granule exocytosis. Furthermore, TRAIL was among the cytotoxic molecules most strongly induced on pDCs following CpG-A stimulation, making the TRAIL–death receptor axis the most immediate candidate interface. However, c-MYC has also been reported to sensitize tumor cells to TRAIL-induced apoptosis through direct transcriptional repression of FLIP74, the opposite direction to the resistance observed here^67,68^. Thus, future studies will need to address these pathways in more detailed. Notably, our screening did not identify a single gene conferred resistance across all three cancer cell lines, and the signal resolved only at the level of the MYC_Targets_V1 program. This argues against a single dominant effector and favors a combined phenotype where several MYC-driven programs together raise the threshold for pDC-mediated killing. This effect appeared very selective as MYC inhibition strongly enhanced pDC-mediated killing in all three cell lines evaluated but did not alter susceptibility to NK-92 cells killing. This points toward a specific interface engaged by pDCs that will have to be addressed in future studies.

By comparing the transcriptomic profiles of pDCs from healthy lungs and lung adenocarcinomas, we also demonstrated that oncogenic MYC activity is a key driver of TA-pDC reprogramming in clinically relevant settings. The marked elevation of IFN signaling in MYC^high^ tumors contrasts sharply with the healthy-like profile observed in MYC_low_ tumors. These results indicate that high oncogenic MYC activity actively alters the pDC phenotype. We propose that this MYC-mediated shift fosters a sustained pro-tumorigenic inflammatory state, offering an explanation for the correlation between high MYC activity and reduced patient survival.

This speaks to our question raised at the outset; why can TA-pDC infiltration predict favorable comes in some settings and poor outcomes in others. Our data advocate that the discriminating variable may lie not in the pDC infiltration and stage, but in the TME. The role of TA-pDC infiltration may thus be relevant for therapeutic outcomes and we suggest should be considered in the context of the renewed effort to target MYC therapeutically, where different MYC inhibitors have finally reached clinical testing^69,70^. It is well-recognized that MYC inhibition can remodel the TME and sensitize refractory tumors to immune checkpoint blockade^71,72^, and our data add a specific cellular mechanism to this, where MYC inhibition restored pDC-mediated killing. Because pDC-activating agents such as intratumoral TLR9 agonists (e.g. vidutolimod) are already in clinical development for activating TA-pDCs and produce durable responses in PD-1 resistant melanoma^73,74^, their combination with MYC inhibition could be attractive to explore in the future. Alternatively, patient stratification based on pDC infiltration in lesions may be considered in ongoing and future clinical trials testing MYC inhibitors efficacy.

Our study had several limitations. First, the in vitro MYC experiments were performed using a stem cell-derived pDC model, which, by nature, serves as a surrogate and may not fully recapitulate the behavior of primary tumor-associated pDCs. Studying primary pDCs remains challenging because of their limited lifespan, poor survival ex vivo, resistance to genetic manipulation, and low abundance. These factors constrain the direct experimentation and interpretation of pDC-specific effects^30,31,75,76^.

Consequently, most data on pDCs have been derived from correlational analyses of human single-cell RNA sequencing, bone marrow–derived models, and murine studies^77–80^. In this regard, our pDC model has been validated in multiple reports to be phenotypically and functionally similar to primary human pDCs isolated from the blood, making it a reasonable and justified choice for investigating pDC function in vitro^31–33^. A second limitation arises from the use of the TCGA data. Although the xCell algorithm provides a practical method for estimating pDC abundance, it cannot account for discrepancies between transcriptomic. However, we tried to overcome these limitations by using scRNA sequencing dataset, which directly assesses the transcriptional profiles of malignant cells and pDCs.

Taken together, our findings indicate that tumor-intrinsic MYC activity affects pDC function and moderates the clinical benefits associated with pDC infiltration in human cancer. We provide a potential explanation for the inconsistent roles attributed to tumor-associated pDCs across different studies and highlight MYC-driven immunosuppression as a previously underappreciated factor shaping the antitumor activity of pDCs. This underscores the need for further mechanistic investigation into how MYC signaling modulates pDC biology and contributes to immune evasion within the tumor microenvironment.

## Author contributions

TWB, ROB, JCL, and MRJ conceived of the study and designed the experiments. TWB performed most of the experiments with assistance from IB, IP, IHN, and CB. Data analyses and interpretations were conducted using TWB, JCL, and MRJ. All experiments were supervised by JCL, ROB, and MRJ. TWB and MRJ took the lead in writing the manuscript. All coauthors have reviewed and edited the final version of the manuscript.

## Data availability

FASTQ files generated from the genome-wide CRISPR screen are available from the corresponding author upon reasonable request, with MaGeCK MLE results available in the supplementary files. RNA sequencing data are available from the BioProject database (BioProject ID: PRJNA1226126). Additional data are available upon reasonable request from the corresponding authors.

## Ethics statement

De-identified umbilical cord blood samples were obtained from scheduled caesarean deliveries of healthy infants at the Department of Gynecology and Obstetrics, Aarhus University Hospital, Denmark. Prior to sample collection, written informed consent was obtained from all the participating mothers. Under Danish legislation, research utilizing completely anonymized biological material is exempt from formal ethical approval requirements (Committee Act / *Komitéloven* §14, stk. 3). All procedures were conducted in strict accordance with the relevant local guidelines and regulations.

Leukocyte cones from healthy donors were obtained from NHS Blood and Transplant (Tooting Blood Donor Centre). All the participants provided written informed consent. Ethical approval was provided by the London - Brent Regional Ethics Committee (REC: 21/LO/0682).

## Acknowledgement

We would like to thank the FACS Core Facility, Aarhus University, Denmark for their invaluable assistance with flow cytometry and to the Science and Technology platforms at Francis Crick Institute, including Flow Cytometry, Genomics and Bioinformatics and Biostatistics for assistance with the CRISPR screen. Finally, we would also like to thank Professor Nicolai Birkbak at Department of Molecular Medicine, Aarhus, Denmark for his guidance on methodologies and statistical analyses

