## Supplementary figures for "Oncogenic MYC activity impairs plasmacytoid dendritic cell function across human cancers"

### FIGURE S1 BJERG et al

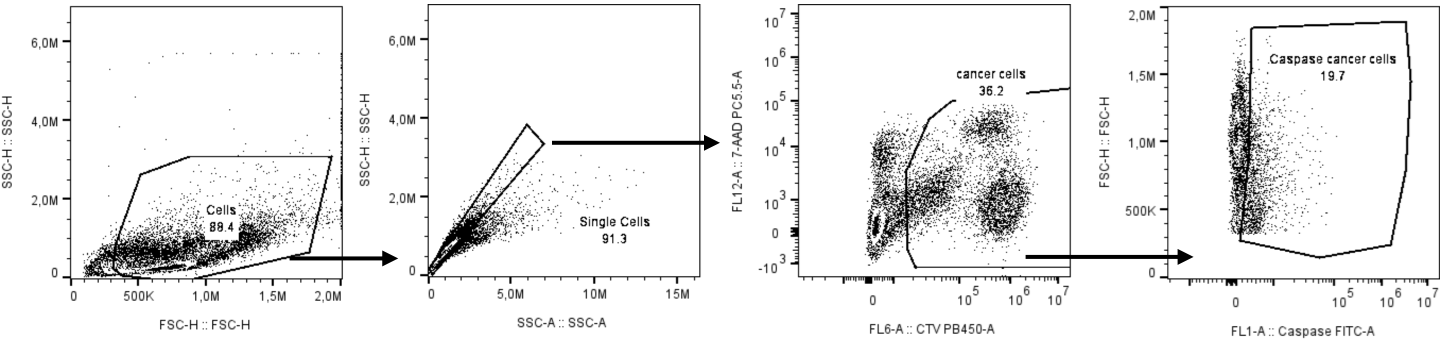


***Figure S1. Gating strategy of Apoptosis assay***
*Gating strategy of isolating fluorescently labeled cancer cells and measure the amount of Caspase 3/7 positive cells. Here exemplified with H2228 cells. Gatings are set based on FMOs and experimental controls.*

### FIGURE S2 BJERG et al

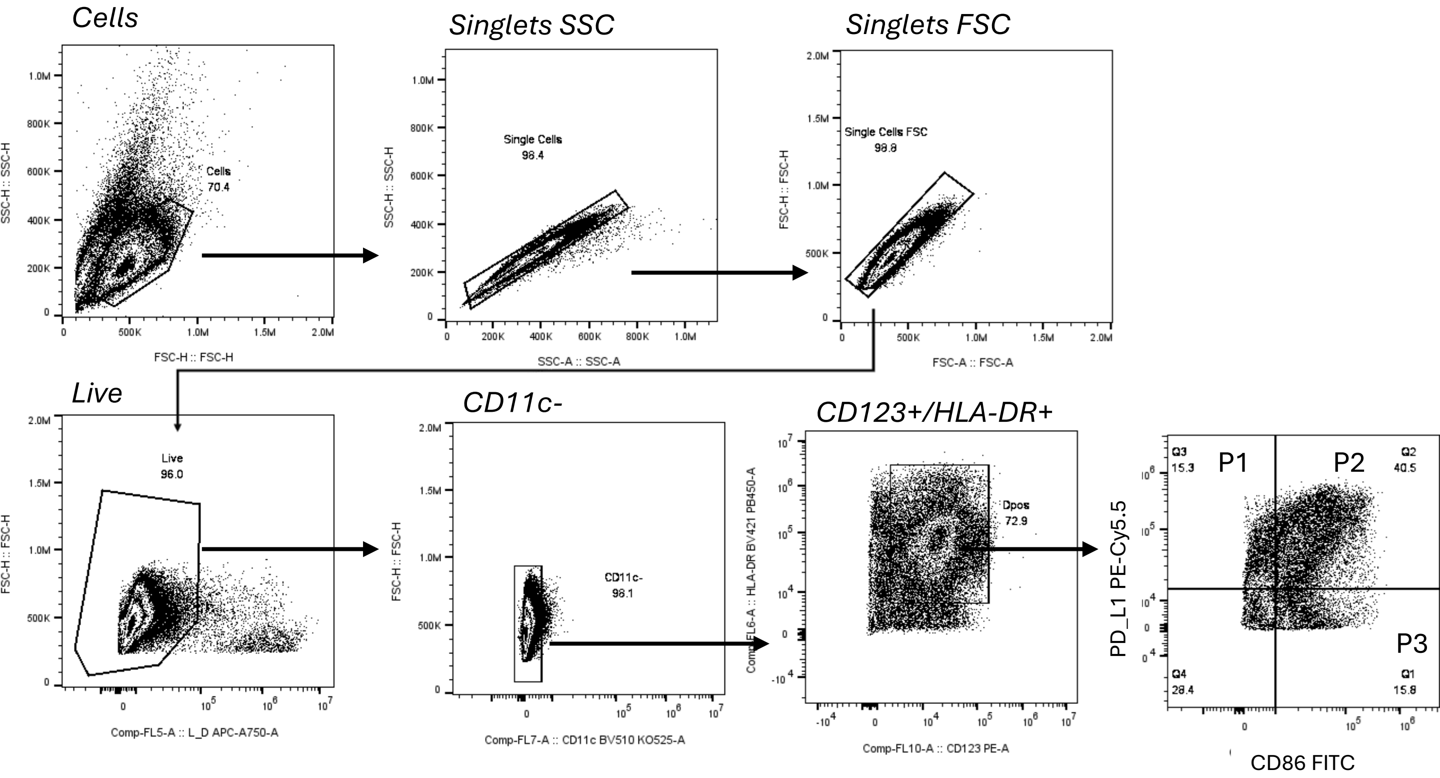



***Figure S2. Gating strategy of HSPC-pDCs***
*Gating strategy of HSPC-pDCs showing the classical P1/P2/P3 population based on HLA-DR, CD123 and PDL1 and CD86 expression*

### FIGURE S3 BJERG et al

**A** **B**

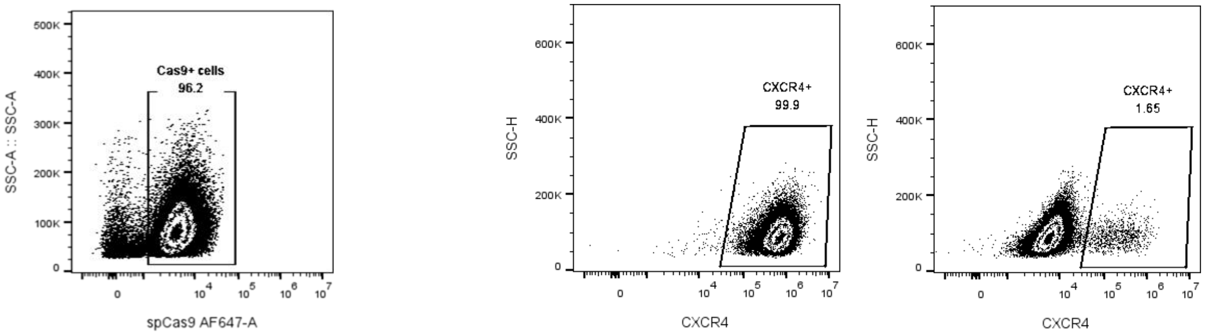



***Figure S3. Cas9 functional validation***

***A)*** *Nalm6 cells were transduced with a Cas9-expressing lentiviral construct and cultured under blasticidin selection (10 µg/mL). Cas9 expression was confirmed by intracellular flow cytometry staining.* ***(B)*** *Nalm6-Cas9 cells were subsequently transduced with a lentiviral construct targeting CXCR4 and cultured for 1 week under puromycin selection (5 µg/mL). CXCR4 knockout efficiency was validated by flow cytometry.*

### FIGURE S4 BJERG et al

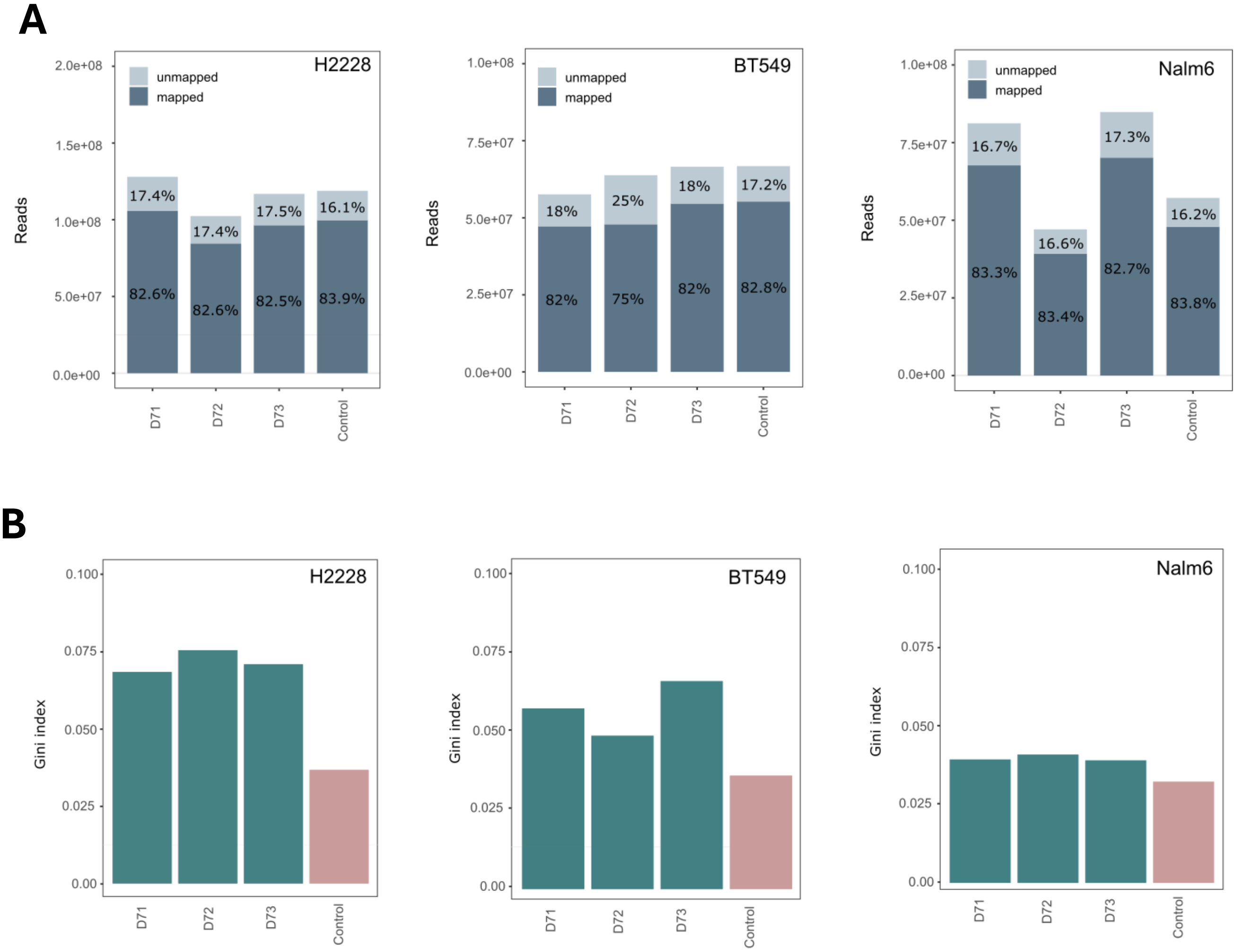



***Figure S4. Quality control of CRISPR library***
***A)*** *sgRNA reads from DNA sequencing was mapped to the Garnett lab CRISPR library. Over 80% of the reads in all samples were mapped to the library* ***B)*** *Gini index of the control and experimental samples The Gini index was calculated to assess sgRNA distribution uniformity. The increasing Gini index of the experimental samples reflects increased skewing of the population, indicating strong biological selection and enrichment/depletion of specific sgRNAs*

### FIG S5 BJERG et al

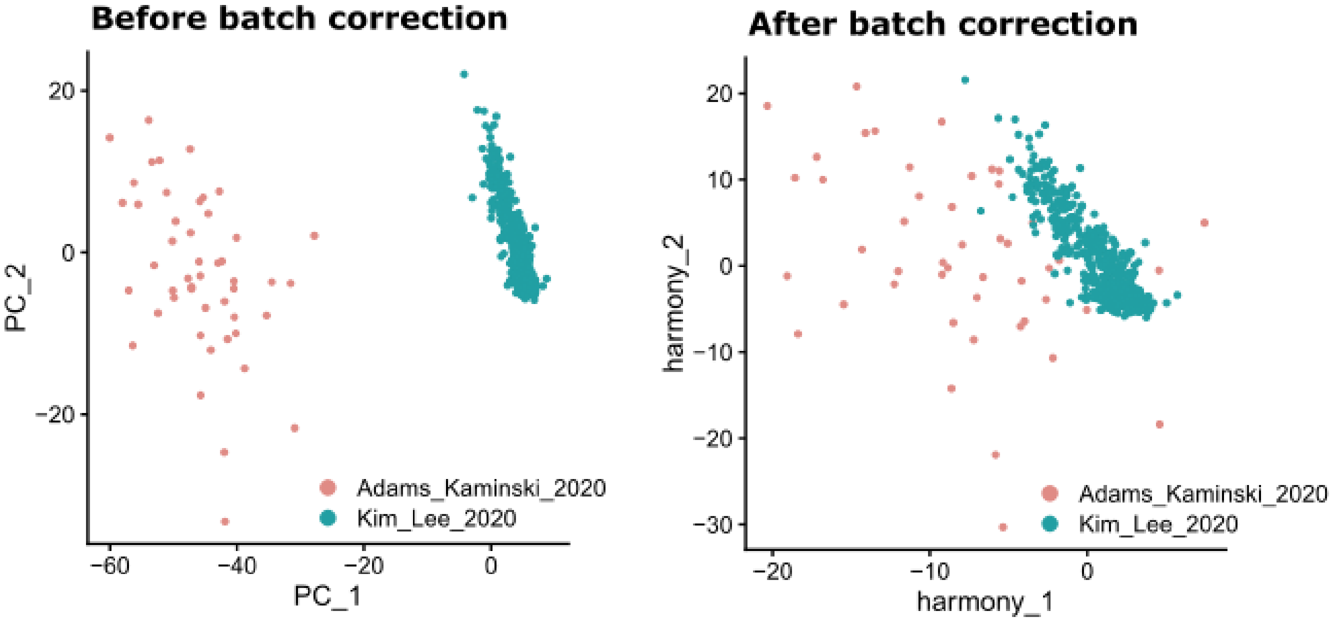


***Figure S5. Principal Component Analysis (PCA) of integrated single-cell datasets.***
*Two-dimensional projection of single-cell transcriptomes onto the first two principal components (PC1 and PC2). Technical batch effects between the two input datasets (Dataset A and Dataset B) were corrected using the Harmony R package.*
