## Supplementary material for "Oncogenic MYC activity impairs plasmacytoid dendritic cell function across human cancers": Tables

### Table S1 BJERG et al

| Specificity | Fluorochrome | Clone | Vendor | Dilution |
|---|---|---|---|---|
| **Viability** | LiveDead FixableNIR | | Invitrogen Cat#: L34975 | 1:2000 |
| **CD14** | NovaFluorBlue585 | 61D3 | Thermo Fisher | 1:400 |
| **CD3** | PE-Fire 640 | SK7 | Sony Biotechnology | 1:400 |
| **CD19** | PerCP | SK1 | Sony Biotechnology | 1:400 |
| **CD11c** | AF700 | ICRF44 | Sony Biotechnology | 1:1600 |
| **CD123*** | PE | 6H6 | Miltenyi Biotec | 1:1600 |
| **CD303*** | APC | AC144 | Miltenyi Biotec | 1:800* |
| **HLA-DR*** | BV650 | G46-6 | BD Biosciences | 1:800 |
| **Perforin*** | PE-CF594 | δG9 | BD Biosciences | 1:160 |
| **Granzyme B*** | BV510 | GB11 | BD Biosciences | 1:400 |
| **TRAIL*** | BV421 | RIK-2 | BD Biosciences | 1:800 |
| **TNF*** | BV605 | Mab11 | Biolegend | 1:400 |
| **Fas Ligand*** | PE-Cy7 | NOK-1 | Biolegend | 1:200 |
| **CD73** | BUV395 | AD2 | BD bioscience | 1:400 |
| **CD86** | BV711 | IT2.2 | Sony Biotechnology | 1:800 |
| **CD69** | BUV563 | FN50 | BD bioscience | 1:400 |
| **IFNa*** | FITC | LT27:295 | Miltenyi Biotec | 1:800* |
| **PD-L1** | PE-Cy5.5 | B7-H1 | BioLegend | 1:200 |
| **Additional reagents** | | | | |
| **Monocyte/<br>tandem dye blocker** | | | Biolegend<br>Cat#: 426103 | 1:10 |
| **Purified human IgG** | | | Sigma Aldrich<br>Cat#: 12511 | 100 ug/mL |
| **Brilliant Stain buffer plus** | | | BD Biosciences<br>Cat#:566385 | 1:5 |
| **Brefeldin A** | | | Biolegend Cat#:420601 | 1:1000 |

***Table S1. Reagents and antibodies used in spectral flow cytometry panel***

### Table S2 BJERG et al

| Cell type |
| --- |
| CD4+ T-cells |
| CD8+ T-cells |
| Macrophages |
| NK cells |
| γδ T-cells |
| NKT cells |
| Neutrophils |
| B cells |

***Table S2. xCell immune cell types used to calculate total immune infiltration score.***
*Mean values of the cell types listed in this table were used to compute the total immune infiltration score for each sample*

### Table S3 BJERG et al

| Study | logHR | SE(logHR) | Hazard Ratio | HR | 95%-CI | Weight (common) | Weight (random) |
|---|---|---|---|---|---|---|---|
| CHOL | -1.0779 | 0.6531 | | 0.34 | [0.09; 1.22] | 0.2% | 0.3% |
| READ | -0.9901 | 0.3809 | | 0.37 | [0.18; 0.78] | 0.5% | 0.9% |
| CESC | -0.8030 | 0.2887 | | 0.45 | [0.25; 0.79] | 0.9% | 1.5% |
| ACC | -0.5156 | 0.2629 | | 0.60 | [0.36; 1.00] | 1.1% | 1.7% |
| MESO | -0.4647 | 0.2572 | | 0.63 | [0.38; 1.04] | 1.1% | 1.8% |
| BRCA | -0.4483 | 0.1660 | | 0.64 | [0.46; 0.88] | 2.7% | 3.5% |
| UCEC | -0.3643 | 0.2910 | | 0.69 | [0.39; 1.23] | 0.9% | 1.5% |
| PRAD | -0.3542 | 0.1195 | | 0.70 | [0.56; 0.89] | 5.3% | 5.1% |
| THCA | -0.3304 | 0.2585 | | 0.72 | [0.43; 1.19] | 1.1% | 1.8% |
| UCS | -0.3034 | 0.3875 | | 0.74 | [0.35; 1.58] | 0.5% | 0.9% |
| HNSC | -0.2976 | 0.1064 | | 0.74 | [0.60; 0.91] | 6.7% | 5.7% |
| ESCA | -0.2937 | 0.2264 | | 0.75 | [0.48; 1.16] | 1.5% | 2.2% |
| COAD | -0.2581 | 0.1598 | | 0.77 | [0.56; 1.06] | 3.0% | 3.7% |
| LIHC | -0.2541 | 0.0896 | | 0.78 | [0.65; 0.92] | 9.4% | 6.6% |
| LUSC | -0.2300 | 0.1410 | | 0.79 | [0.60; 1.05] | 3.8% | 4.3% |
| OV | -0.2071 | 0.1029 | | 0.81 | [0.66; 0.99] | 7.1% | 5.9% |
| KICH | -0.1739 | 0.3381 | | 0.84 | [0.43; 1.63] | 0.7% | 1.1% |
| BLCA | -0.1116 | 0.1349 | | 0.89 | [0.69; 1.17] | 4.1% | 4.5% |
| TGCT | -0.1084 | 0.3888 | | 0.90 | [0.42; 1.92] | 0.5% | 0.9% |
| STAD | -0.0946 | 0.1464 | | 0.91 | [0.68; 1.21] | 3.5% | 4.1% |
| PAAD | -0.0857 | 0.1462 | | 0.92 | [0.69; 1.22] | 3.5% | 4.1% |
| LUAD | -0.0424 | 0.0830 | | 0.96 | [0.81; 1.13] | 10.9% | 7.0% |
| LGG | -0.0388 | 0.0823 | | 0.96 | [0.82; 1.13] | 11.1% | 7.0% |
| GBM | -0.0203 | 0.1214 | | 0.98 | [0.77; 1.24] | 5.1% | 5.1% |
| SKCM | 0.0114 | 0.2691 | | 1.01 | [0.60; 1.71] | 1.0% | 1.7% |
| PCPG | 0.0306 | 0.2306 | | 1.03 | [0.66; 1.62] | 1.4% | 2.1% |
| SARC | 0.0467 | 0.1474 | | 1.05 | [0.78; 1.40] | 3.5% | 4.1% |
| KIRC | 0.0542 | 0.1237 | | 1.06 | [0.83; 1.35] | 4.9% | 5.0% |
| KIRP | 0.1328 | 0.2302 | | 1.14 | [0.73; 1.79] | 1.4% | 2.2% |
| UVM | 0.2563 | 0.3775 | | 1.29 | [0.62; 2.71] | 0.5% | 0.9% |
| THYM | 0.3552 | 0.2234 | | 1.43 | [0.92; 2.21] | 1.5% | 2.3% |
| DLBC | 0.7607 | 0.4442 | | 2.14 | [0.90; 5.11] | 0.4% | 0.7% |
| **Common effect model** | | | | **0.86** | **[0.82; 0.91]** | **100.0%** | **.** |
| **Random effects model** | | | | **0.85** | **[0.79; 0.92]** | **.** | **100.0%** |

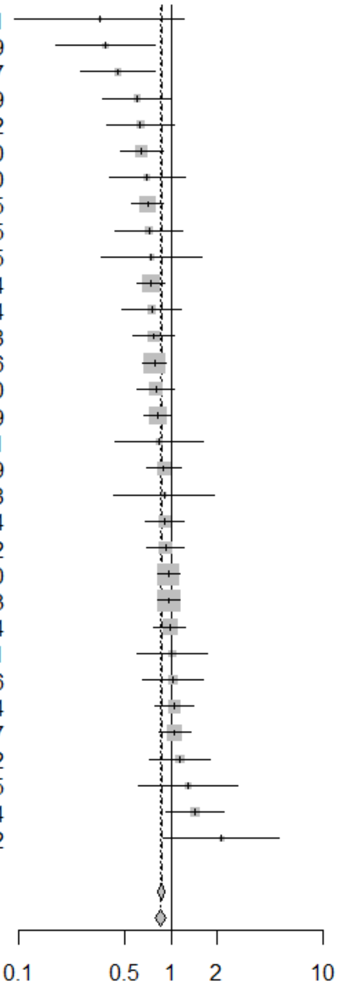


Heterogeneity: $I^2$ = 38.1%, $\tau^2$ = 0.0136, $p$ = 0.0165

**Table S3. pDC infiltration correlates with increased progression-free survival.**
Hazard ratios for plasmacytoid dendritic cell (pDC) infiltration across different cancer types were estimated using a Cox proportional hazards model. Both fixed-effect and random-effect models were applied across all cancers to assess the overall impact of pDC infiltration on progression-free survival.

### Table S4 BJERG et al

| Study | logHR | SE(logHR) | Hazard Ratio | HR | 95%-CI | Weight (common) | Weight (random) |
|---|---|---|---|---|---|---|---|
| CHOL | -0.2072 | 0.2844 | | 0.81 | [0.47; 1.42] | 0.6% | 1.4% |
| UCEC | -0.1746 | 0.1333 | | 0.84 | [0.65; 1.09] | 2.8% | 3.6% |
| STAD | -0.1641 | 0.0891 | | 0.85 | [0.71; 1.01] | 6.2% | 4.8% |
| OV | -0.1434 | 0.1461 | | 0.87 | [0.65; 1.15] | 2.3% | 3.3% |
| KIRC | -0.0705 | 0.0843 | | 0.93 | [0.79; 1.10] | 6.9% | 4.9% |
| READ | -0.0542 | 0.3232 | | 0.95 | [0.50; 1.78] | 0.5% | 1.2% |
| GBM | -0.0224 | 0.1038 | | 0.98 | [0.80; 1.20] | 4.6% | 4.4% |
| THYM | -0.0121 | 0.2872 | | 0.99 | [0.56; 1.73] | 0.6% | 1.4% |
| DLBC | 0.0330 | 0.3493 | | 1.03 | [0.52; 2.05] | 0.4% | 1.0% |
| COAD | 0.0531 | 0.1180 | | 1.05 | [0.84; 1.33] | 3.5% | 4.0% |
| ESCA | 0.0647 | 0.1253 | | 1.07 | [0.83; 1.36] | 3.1% | 3.8% |
| THCA | 0.1223 | 0.1739 | | 1.13 | [0.80; 1.59] | 1.6% | 2.8% |
| LUAD | 0.1467 | 0.0718 | | 1.16 | [1.01; 1.33] | 9.5% | 5.3% |
| BRCA | 0.1527 | 0.0950 | | 1.17 | [0.97; 1.40] | 5.4% | 4.6% |
| LUSC | 0.1587 | 0.0957 | | 1.17 | [0.97; 1.41] | 5.4% | 4.6% |
| HNSC | 0.1606 | 0.0800 | | 1.17 | [1.00; 1.37] | 7.7% | 5.1% |
| BLCA | 0.1630 | 0.0878 | | 1.18 | [0.99; 1.40] | 6.4% | 4.8% |
| PCPG | 0.1683 | 0.2712 | | 1.18 | [0.70; 2.01] | 0.7% | 1.5% |
| CESC | 0.1818 | 0.1706 | | 1.20 | [0.86; 1.68] | 1.7% | 2.8% |
| UCS | 0.2017 | 0.2426 | | 1.22 | [0.76; 1.97] | 0.8% | 1.8% |
| SARC | 0.2446 | 0.0990 | | 1.28 | [1.05; 1.55] | 5.0% | 4.5% |
| TGCT | 0.2629 | 0.2870 | | 1.30 | [0.74; 2.28] | 0.6% | 1.4% |
| LIHC | 0.2999 | 0.0846 | | 1.35 | [1.14; 1.59] | 6.9% | 4.9% |
| PRAD | 0.3199 | 0.1150 | | 1.38 | [1.10; 1.73] | 3.7% | 4.1% |
| LGG | 0.3462 | 0.0885 | | 1.41 | [1.19; 1.68] | 6.3% | 4.8% |
| PAAD | 0.3508 | 0.1493 | | 1.42 | [1.06; 1.90] | 2.2% | 3.3% |
| SKCM | 0.4306 | 0.2896 | | 1.54 | [0.87; 2.71] | 0.6% | 1.4% |
| KIRP | 0.4837 | 0.1919 | | 1.62 | [1.11; 2.36] | 1.3% | 2.5% |
| MESO | 0.5295 | 0.1671 | | 1.70 | [1.22; 2.36] | 1.8% | 2.9% |
| UVM | 0.6728 | 0.3133 | | 1.96 | [1.06; 3.62] | 0.5% | 1.2% |
| ACC | 1.3634 | 0.3606 | | 3.91 | [1.93; 7.93] | 0.4% | 1.0% |
| KICH | 1.4849 | 0.5319 | | 4.41 | [1.56; 12.52] | 0.2% | 0.5% |
| **Common effect model** | | | | **1.16** | **[1.11; 1.21]** | **100.0%** | **.** |
| **Random effects model** | | | | **1.18** | **[1.09; 1.27]** | **.** | **100.0%** |

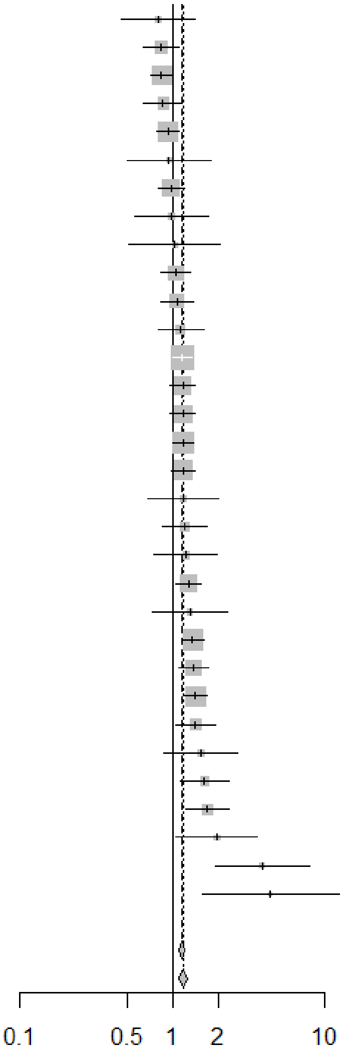


Heterogeneity: $I^2 = 60.4\%$, $\tau^2 = 0.0227$, $p < 0.0001$

**Table S4. MYC activity correlates with poor clinical outcome across multiple cancer types**
Hazard ratios for MYC activity were estimated using a Cox proportional hazards model based on progression-free survival. Expression of MYC target genes was used as a proxy for MYC activity. Both fixed-effect and random-effect models were applied across all cancer types in The Cancer Genome Atlas (TCGA) dataset to determine the overall impact of MYC activity.
